# Hippocampal Proteomic Alterations Induced by Status Epilepticus Persist Following CSF1R-Mediated Microglial Depletion

**DOI:** 10.64898/2026.11.30.770331

**Authors:** Season K. Wyatt-Johnson, Yibo Li, Zahra Sadri, Uma K. Aryal, Amy L. Brewster

## Abstract

**Rationale:** Microglia are key regulators of neuroinflammatory and phagocytic signaling following status epilepticus (SE), processes closely linked to circuit reorganization, epileptogenesis, and cognitive dysfunction. Although pharmacological inhibition of colony-stimulating factor 1 receptor (CSF1R) with PLX3397 reduces microglial abundance after SE, our previous study found that this intervention failed to improve hippocampal-dependent cognitive outcomes during epileptogenesis. While these findings suggest persistent molecular and inflammatory alterations may continue despite microgliosis suppression, it remains unknown how CSF1R inhibition affects the hippocampal proteome after SE. Therefore, we investigated whether PLX3397 treatment during epileptogenesis modifies SE-induced alterations in the hippocampal proteome and inflammatory profile, focusing on pathways linked to neuroinflammation, synaptic remodeling, cellular injury, and network dysfunction.

**Methods:** Male Sprague-Dawley rats underwent pilocarpine-induced SE or saline treatment. SE was terminated with diazepam after 1 hour. Rats received PLX3397 (50 mg/kg/day) or control chow for 21 days following SE. Hippocampal homogenates were analyzed using label-free LC-MS/MS proteomics, western blotting, and multiplex ELISA. We assessed differentially expressed proteins (DEPs) and enriched pathways using partial least-squares discriminant analysis, Gene Ontology, and KEGG analyses.

**Results:** SE caused persistent hippocampal proteomic changes that affected pathways related to neuronal and synaptic structure, metabolism, the cytoskeleton, immune response, and astrocyte injury, consistent with ongoing network remodeling. PLX3397 treatment did not significantly reverse these effects and only had a minimal impact on controls. However, it selectively normalized some proteins after SE, while persistent astrocyte reactivity and injury markers remained. SE increased TREM2 and mTOR signaling (P-S6), which PLX3397 did not affect, and cytokine analysis showed a disrupted inflammatory network that PLX3397 did not fully restore.

**Conclusion:** SE drives widespread, long-lasting alterations in the hippocampal proteome and inflammation that affect multiple cell types and functional pathways. Microglial reductions with PLX3397 produced only selective, partial molecular correction of the hippocampal proteome, primarily within neuronal and metabolic domains, while failing to resolve astrocytic activation and broader injury-associated signaling. These persistent molecular abnormalities likely contribute to the lasting cognitive impairments caused by SE, which may be sustained by neuroimmune mechanisms independent of microglia-CSFR1 or by compensatory mechanisms.

## Introduction

Microglia, the resident immune cells of the central nervous system (CNS), play critical roles in immune surveillance and in maintaining neural circuit integrity under both physiological and pathological conditions (1, 2), including status epilepticus (SE) and temporal lobe epilepsy (TLE) (3). Under basal conditions, microglia exhibit a highly ramified morphology that supports continuous monitoring of the brain parenchyma. In response to prolonged seizures such as SE, however, microglia rapidly become reactive, producing inflammatory cytokines and undergoing pronounced morphological transformations into hypertrophic and amoeboid shapes (3). These changes occur over time, with peak hippocampal microgliosis observed about 2-3 weeks after SE, coinciding with neuronal loss, synaptic remodeling, and the emergence of cognitive impairments. Although these observations suggest that microglia contribute to SE-induced neuropathology, their precise role, whether detrimental, compensatory, or context-dependent, remains incompletely understood.

To directly interrogate microglial function in epilepsy, multiple studies have employed pharmacological and pharmacogenetic approaches targeting the colony-stimulating factor 1 receptor (CSF1R) (4–11), a key regulator of microglial survival and proliferation (12–15), by modulating downstream activation of the mechanistic target of rapamycin (mTOR) and the extracellular-signal-regulated kinase (ERK) pathways (14, 16). In rodent models of acquired TLE, inhibition of CSF1R signaling has been widely employed to reduce microglial populations. However, these studies have yielded conflicting outcomes. Some studies demonstrated reductions in seizure burden (4, 5) or improvements in cognitive outcomes (5, 11), whereas others showed worsened seizure phenotypes (6–9) or no measurable benefit on seizures (5, 11) or memory function (10). Importantly, the effects of microglial depletion appear to depend on the timing of intervention, differing between epileptogenesis (5, 10, 11) and established epilepsy (4–6). In our previous study using the rat pilocarpine model of SE, treatment with the CSF1R inhibitor PLX3397 during epileptogenesis significantly reduced hippocampal microgliosis, yet failed to improve performance on hippocampal-dependent memory tasks (10). These findings suggested that suppression of microglial abundance alone may be insufficient to restore cognitive function after SE and raised the possibility that persistent molecular alterations within the hippocampus continue despite partial microglial depletion.

Despite the widespread use of CSF1R inhibitors to modulate microglia in preclinical epilepsy models, no study has comprehensively examined how microglial suppression alters the global hippocampal proteomic landscape after SE. This is a critical gap, as long-lasting alterations in protein expression may contribute to sustained network dysfunction, neuroinflammatory signaling, and behavioral impairments after SE. Building directly on our previous behavioral study (10), we used the remaining hippocampal homogenates from the same cohort of rats to determine whether PLX3397-mediated suppression of microgliosis was associated with broader molecular rescue at the proteomic level. Using unbiased LC-MS-based proteomics, we sought to (1) examine overall proteomic changes in the hippocampus three weeks after SE, (2) determine whether PLX3397 treatment reverses SE-induced changes, (3) analyze immune and inflammatory pathways, and (4) assess whether lasting proteomic changes could explain the persistent learning and memory deficits caused by SE that microglial depletion by PLX3397 treatment does not resolve. Consistent with NIH principles of reduction, refinement, and replacement, this study used previously collected tissue samples to maximize data yield and minimize additional animal use.

## Materials and Methods

### Animals

Male Sprague Dawley rats (150-200 grams) (Envigo) were housed individually in cages at a temperature of 22 °C in the Psychological Sciences Building at Purdue University. They followed a 12-hour light/dark cycle (8:00-20:00) and had unlimited food and water. We weighed and handled the rats daily. All procedures were conducted in accordance with institutional and NIH guidelines and were approved by the Purdue Institutional Animal Care and Use Committee (Protocol #1309000927).

### Induction of SE

Pilocarpine was used to induce SE as previously described (10). Briefly, rats received an intraperitoneal (i.p.) injection of scopolamine methylbromide (1mg/kg) 30 minutes before pilocarpine hydrochloride (280-300mg/kg; i.p.) (SE rats) or saline (controls). Pilocarpine-induced seizures were scored according to a modified Racine scale (1 = rigid posture, mouth moving; 2 = tail clonus; 3 = partial body clonus, head bobbing; 4 = rearing; 4.5 = severe whole-body clonic seizures while retaining posture; 5 = rearing and falling; 6 = tonic–clonic seizure with jumping or loss of posture) (17). Rats reaching stage 6 were used. SE was interrupted with diazepam (10mg/kg; i.p.) one hour after onset.

### PLX3397 treatment

PLX3397 (Selleckchem) was mixed into rodent chow (Envigo; 455 mg/kg) to achieve a dose of 50 mg/kg/day. The control group was fed standard chow (SC). Rats were given this food from day 1 to 21 after SE (10).

### Perfusion

Rats were deeply anesthetized with a lethal dose of Beuthanasia (200mg/kg) and perfused with ice-cold 1X phosphate-buffered saline (PBS) to remove blood. The hippocampal tissues were subdissected and frozen at -80 °C. Hippocampi were homogenized in ice-cold 1XPBS as previously described (10), and processed for mass spectrometry, immunoblotting, and multiplex ELISA following established protocols (18, 19).

### Proteomics sample preparation

Hippocampal tissue homogenates were processed for mass spectrometry at the Purdue University Proteomic facility following the same protocols previously described (18, 20). Briefly, samples were resuspended in 100 mM ABC and homogenized in Precellys vials (Bertin Technologies SAS, France) (90 s, 6500 rpm). Protein concentration was measured by the BCA assay (Pierce Chemical Co., USA), and 50 µg of protein (equivalent volume) was precipitated with 4 volumes of cold (-20 °C) acetone overnight at -20 °C. After centrifugation (13,500 × *g,* 15 min at 4 °C), the supernatant was removed, and the pellets were briefly vacuum-dried, resuspended in 10 mM dithiothreitol in 8 M urea, and incubated at 37 °C for 1 hour. An equal volume of alkylating solution (195 mL acetonitrile (ACN), 1 mL triethylphosphate, 4 mL Iodoethanol) was added, followed by a second 1 h incubation at 37 °C and vacuum drying. Samples were digested with Lys-C/Trypsin (1:25 enzyme: protein) in 50 mM ammonium bicarbonate using a barocycler (60 cycles, 50 °C). Peptides were desalted using C18 MicroSpin columns (The Nest Group, Inc., US), dried, and resuspended in 3% acetonitrile, 0.1% formic acid in Milli-Q water.

### Liquid Chromatography-Tandem Mass Spectrometry (LC-MS/MS) analysis

Peptides were analyzed using a Dionex UltiMate 3000 RSLC nano System coupled to an Orbitrap Fusion Lumos Tribrid mass spectrometer (Thermo Fisher Scientific) as previously described (21). Reverse-phase peptide separation was performed with a trap column (300 mm ID x 5 mm) packed with 5 mm 100 Å PepMap C18 medium connected to a 50 cm × 75 µm inner diameter analytical column packed with 2 µm 100 Å PepMap C18 silica (Thermo Fisher Scientific) at 50°C. Mobile phase A consisted of 2% ACN, 98% water, and 0.1% formic acid (FA), and mobile phase B consisted of 80% ACN, 20% water, and 0.1% FA. Samples were loaded onto the trap column in 3% ACN/0.1% FA at 5 µL/min for 5 min and separated at 200 nL/min using a 160 min gradient: 6.5-27% solvent B over 82 min, 27-40% over 8 min, 40-100% over 7 min, held at 100% B for 7 min, then returned to 2% B and equilibrated for 15 min. Columns were further washed and equilibrated with three 30 min gradients between runs. Data were acquired in the Orbitrap using HCD fragmentation in data-dependent acquisition mode (5 s cycle time). MS scans were collected over 350 to 1600 m/z at 120,000 resolution (Automatic gain control (AGC) target 4 × 10⁵, max injection time 50 ms, dynamic exclusion 30 s, intensity threshold 5 × 10⁴). MS/MS spectra were acquired at a resolution of 15,000.

### LC-MS/MS Data Analysis

LC-MS/MS data were processed using MaxQuant software (version 1.6.3.3), with the combined non-redundant rat protein sequences from the Uniprot database (www.uniprot.org) for protein identification and label-free quantification. The following parameters were used for database searches: precursor mass tolerance of 10 ppm; enzyme specificity of trypsin/Lys-C enzyme allowing up to 2 missed cleavages; oxidation of methionine (M) as a variable modification and iodoethanol (C) as a fixed modification. The false discovery rate (FDR) for peptide spectral matches and protein identification was set to 0.01. Proteins with LFQ # 0 and MS/MS (spectral counts) ≥2 were considered true and used for downstream bioinformatic analysis and visualization.

### Proteomics computational analysis

For the subsequent statistical analyses, Intensity-Based Absolute Quantification (iBAQ) was examined, and the dataset was limited to proteins quantified in at least half of the samples in each condition, as previously described (18, 20). Missing values were imputed using K-nearest neighbors (KNN) imputation with *k* = 10, and normalization was performed. Volcano plots, Partial Least Squares Discriminant Analysis (PLS-DA), and hierarchical cluster analysis were performed in R software (version 4.4.0).

### Bioinformatics analysis

For hierarchical clustering, Euclidean distance was used as the similarity measure, and complete linkage was employed to merge clusters. The web-based tool ShinyGO 0.76 (http://bioinformatics.sdstate.edu/go/) was used to perform enrichment analysis of differentially expressed proteins (DEPs), analyzing Gene Ontology (GO) and Kyoto Encyclopedia of Genes and Genomes (KEGG) pathways (18, 20). The GO classification included biological processes (BP), molecular functions (MF), and cellular components (CC). A P-value < 0.05 was set as the significance threshold. For KEGG pathway enrichment analysis, DEPs were mapped to the KEGG database to identify enriched pathways.

### Western blot (WB)

Hippocampi were homogenized in ice-cold 1XPBS and processed for immunoblotting as previously described (10). A protein assay (Bio-Rad, Hercules, CA) was used to determine protein concentration. Samples were diluted with Laemmli buffer, separated via SDS-PAGE in 10% Tris-glycine gels, and transferred to polyvinylidene fluoride membranes (Cat# 88518, GE Healthcare, Chicago, IL). Membranes were blocked (5% non-fat milk diluted in 1X PBS + 0.1% Tween) at room temperature for 1 hour on a rocking platform, followed by overnight incubation at 4°C with primary antibodies against P-S6 (240/244) (Cell signaling, Cat# 5364), T-S6 (Cell Signaling, Cat# 2317), PSD95, (Millipore, Cat# MABN68), Kv4.2 and HCN1 (UC Davis/NIH Neuromab Facility, 75-016 & 75-110, respectively), Trem2 (Cell Signaling, Cat# 91068) and β-actin (Cell Signaling, Cat# 3700). After multiple washes, membranes were incubated with HRP-linked secondary antibodies: anti-rabbit (1:2K; ab205718; Abcam) or anti-mouse (1:2K; ab205719; Abcam). Immunoreactive bands were visualized using an ECL Western blotting detection reagent (GE Healthcare) and captured on autoradiography film (BX57, MIDSCI, St. Louis, MO). Membranes were stripped with stripping buffer (25 mM glycine, pH 2.0, 10% SDS) for 2 hrs at RT, washed in 1X PBS with 0.1% Tween, and then reprobed with different primary antibodies.

### Densitometry analysis for Western Blot

The relative pixel density of each immunoreactive band was measured using ImageJ software (NIH) version 1.49. The background signal was recorded and subtracted from the bands. Proteins of interest were normalized to the loading control within the same lane or sample.

### Enzyme-linked Immunoassay (ELISA)

Cytokine levels were assessed using a multiplex ELISA kit from BioRad (Cat. #171K1002M), which included GM-CSF, IFN-γ, IL-1α, IL-1β, IL-2, IL-4, IL-5, IL-6, IL-10, IL-12 (p70), IL-13, and TNF-α. Kits were processed according to the manufacturers’ instructions, with hippocampal homogenates diluted in 1X PBS at equal dilutions and protein concentrations. Laboratory personnel conducted the analysis blinded to group assignments.

### Statistical analysis

The differences between two groups were evaluated using the Student’s *t*-test, uncorrected. FDR correction (Benjamini-Hochberg) was performed and was included in Additional file 1: Table S1. For comparisons involving all four groups (C, C+PLX, SE, SE+PLX), a two-way ANOVA was performed with Tukey’s multiple comparison test. The plots were generated in R (version 4.4.0) and GraphPad Prism software (version 10.2.0). Differences were considered statistically significant at *p* < 0.05. Significantly altered proteins are included in Supplementary Table 1.

## Results

### Proteomic profiling reveals distinct protein expression changes following SE induction in rats

In our previous study, PLX3397 treatment significantly attenuated SE-induced microgliosis (Fig. 1A) but did not improve memory performance (10), raising questions about the molecular mechanisms underlying persistent SE-induced memory deficits. Memory performance in that study was assessed in four experimental groups (C+SC, n = 10; C+PLX, n = 10; SE+SC, n = 10; and SE+PLX, n = 7). To investigate these mechanisms, we performed label-free quantitative proteomic analysis of hippocampal whole-tissue homogenates obtained from a subset of animals from the same study (Fig. 1). PLX3397 was administered in the chow immediately after SE induction and continued for 3 weeks, resulting in a significant reduction in microglial populations in both control and SE groups (Fig. 1A; n = 9-14/group) (10). The remaining hippocampal homogenates from five animals per group, randomly selected, were subsequently processed for LC–MS-based proteomic profiling (Fig. 1A). PLS-DA revealed clear separation among C+SC, C+PLX, SE+SC, and SE+PLX groups (n = 5/group), indicating distinct proteomic signatures across experimental groups (Fig. 1B). Quantification of component 1 and component 2 scores confirmed significant group-wise segregation (Fig. 1C-D). Component 1 defined significant differences between SE and their respective controls regardless of PLX3397 treatment [Fig. 1C; F(1,16) = 607.5, *p* < 0.0001]. Interestingly, component 2 defined more differences between SE and PLX3397 treatment [Fig. 1D; F(1,16) = 46.01, *p* < 0.0001]. Differential expression analysis using volcano plots showed minimal changes between C+SC and C+PLX (Fig. 1E), pronounced alterations between C+SC and SE+SC (Fig. 1F), and selective protein modulation after PLX3397 treatment in SE animals compared with SE+SC (Fig. 1G) or C+PLX (Fig. 1H). A heatmap of significantly altered proteins further highlights robust expression differences across all the groups (Fig. 1I).

**Figure 1.**
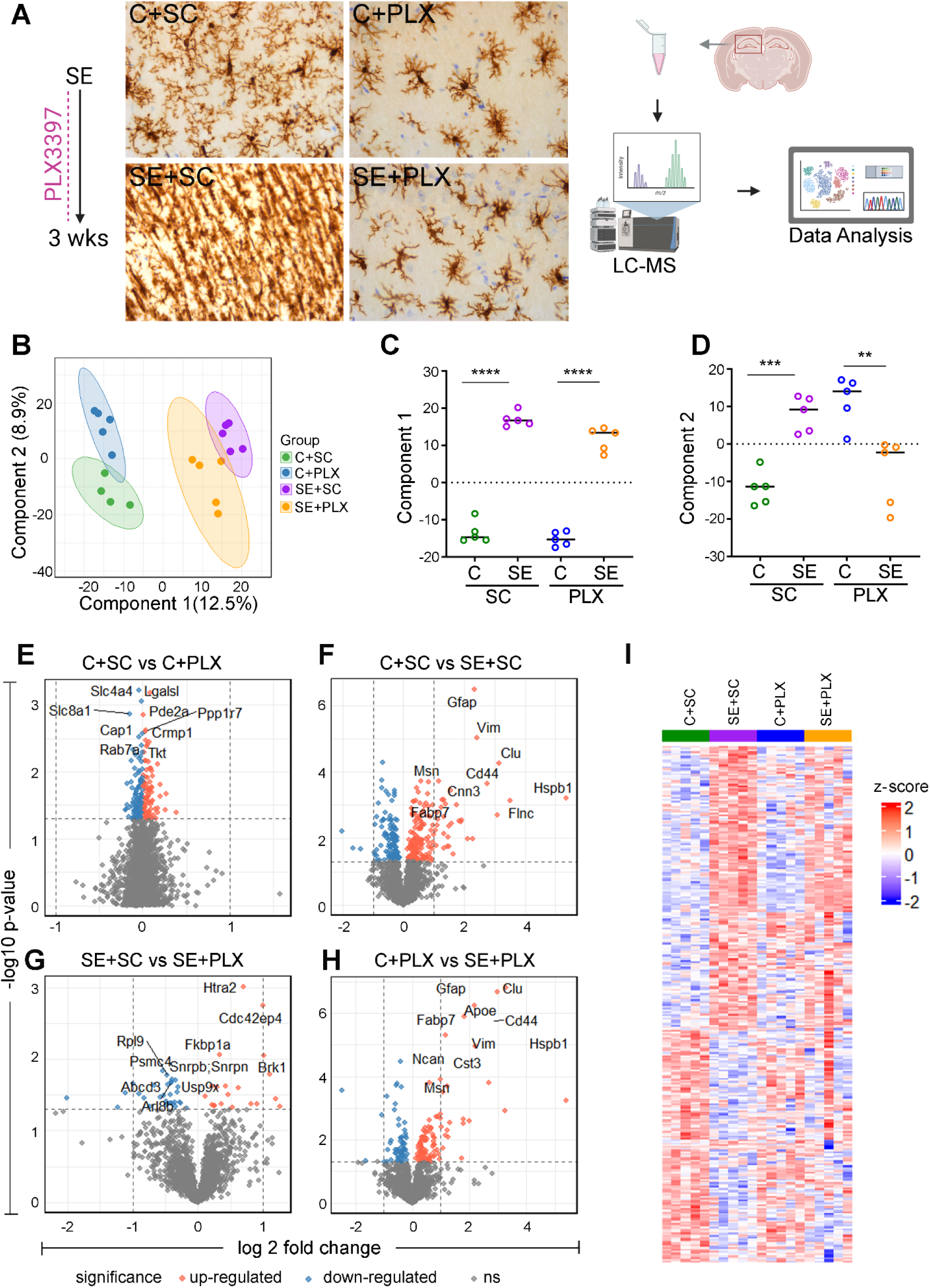
Global proteomic profiling reveals distinct clustering and differential protein expression across SE and PLX3397 treatment. (A) Schematic illustration of the experimental workflow accompanied by representative images of IBA1 immunostaining of the CA1 hippocampal region of control (C) and status epilepticus (SE) groups treated with standard chow (SC) or PLX3397 (PLX). PLX3397 was administered for 3 weeks following SE induction. Brain tissues were collected for LC–MS-based proteomic analysis and downstream bioinformatic analyses. The immunohistochemistry images are the same as those reported in our original publication (See Ref #10). (B) Partial Least Squares Discriminant Analysis (PLS-DA) of C+SC, C+PLX, SE+SC, and SE+PLX groups, showing distinct clustering based on global proteomic profiles. Each data point represents an individual rat. (C-D) Component 1 (C) and Component 2 (D) scores derived from the PLS-DA model, demonstrating significant separation among experimental groups. Each dot represents an individual animal. (E-H) Volcano plots showing differentially expressed proteins between C+SC and C+PLX (E), C+SC and SE+SC (F), SE+SC and SE+PLX (G), and C+PLX and SE+PLX (H). Red and blue dots indicate significantly upregulated and downregulated proteins, respectively, whereas gray dots indicate proteins that were not significantly altered. Statistical significance was determined using Student’s *t*-test. P values for significantly altered proteins are provided in Supplementary Table 1. (I) Heatmap showing scaled protein expression levels (z-scores) of significantly altered proteins across the four experimental groups (C+SC, SE+SC, C+PLX, and SE+PLX). Samples and proteins were clustered based on similarity in expression patterns. *p < 0.05, ** p<0.01, *** p<0.001, **** p<0.0001.

GO and KEGG pathway analyses revealed minimal functional enrichment between C+SC and C+PLX groups, primarily involving metabolic and mitochondrial pathways (Supplementary Fig. 1). In contrast, C+SC versus SE+SC comparisons showed robust enrichment in pathways associated with synaptic integrity and neuronal health (Supplementary Fig. 2), whereas PLX3397-treated groups exhibited alterations primarily in cellular organization, cell junctions, and amino acid biosynthesis (Supplementary Figs. 3 and 4). Overall, SE induced substantial pathway changes, while PLX3397 treatment had comparatively modest effects.

### Differential protein expression across SE and PLX-treated groups

To evaluate SE- and PLX3397-dependent proteomic changes in the hippocampus, we compared the differentially expressed proteins identified in the C+SC vs. SE+SC and C+PLX vs. SE+PLX groups. We identified 62 overlapping up-regulated proteins and 20 down-regulated proteins (Fig. 2A). A heatmap of the top 30 overlapping up-regulated proteins (ranked by p-value) and all 20 overlapping down-regulated proteins revealed that SE-induced increases were predominantly associated with astrocytic/glial proteins, whereas decreases primarily involved neuronal and synaptic proteins (Fig. 2B). Some of these relevant proteins are highlighted in Figure 2C-N, and all comparisons and p-values are provided in Additional File 1. PLX3397 treatment did not substantially alter SE-induced increases in six representative proteins (Fig. 2C-H), including the astrocytic activation markers GFAP and Vim, injury-associated proteins CD44 and S100a4 (22, 23), and lipid metabolism/transport proteins Apoe and Clu (24). All six exhibited significant main effects of SE (GFAP: F(1,16) = 491.2; Vim: F(1,16) = 198.6; CD44: F(1,16) = 205.4; S100a4: F(1,16) = 109.2; Apoe: F(1,16) = 167.7; Clu: F(1,16) = 320.5; all *p* < 0.0001), with elevated expression following SE regardless of PLX3397 treatment.

**Figure 2.**
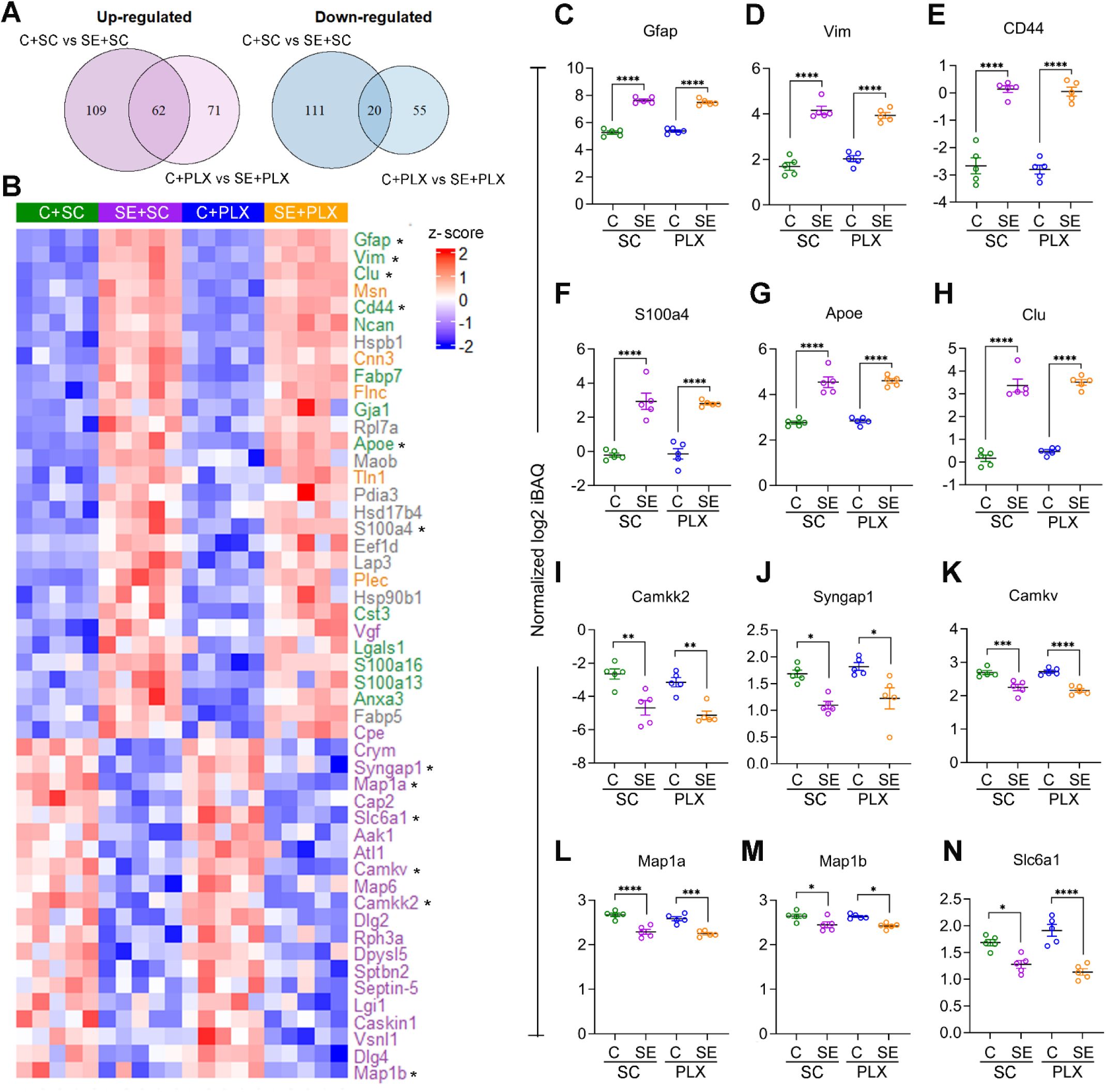
Common SE-induced alterations in protein abundance in SC- and PLX-treated groups. (A) Venn diagrams showing the overlap of upregulated (left) and downregulated (right) proteins identified in the C+SC vs. SE+SC and C+PLX vs. SE+PLX comparisons. Experimental groups consisted of control (C) and status epilepticus (SE) groups treated with standard chow (SC) or PLX3397 (PLX). (B) Heatmap showing the relative abundance of the top 30 commonly upregulated proteins ranked by p-value and all 20 commonly downregulated proteins. Protein abundance values were standardized by row using Z-scores. Colored protein labels indicate functional categories: green, astrocytic/glial; purple, neuronal/synaptic; orange, cytoskeletal; and gray, other cellular proteins. Asterisks indicate proteins selected for individual quantification in panels C-N. (C-H) Normalized protein abundance (log₂ iBAQ) of representative commonly upregulated proteins: GFAP (C), Vim (D), CD44 (E), S100a4 (F), Apoe (G), and Clu (H). (I-N) Normalized protein abundance (log₂ iBAQ) of representative commonly downregulated proteins: Camkk2 (I), Syngap1 (J), Camkv (K), Map1a (L), Map1b (M), and Slc6a1 (N). Each data point represents an individual biological sample. n= 5 / group. Data are presented as mean ± SEM. *p < 0.05, **p < 0.01, ***p < 0.001, and ****p < 0.0001 by two-way ANOVA with Tukey’s multiple comparison test.

Additionally, PLX3397 treatment did not substantially alter SE-induced decreases in cytoskeletal and synapse-associated proteins. Six representative proteins with pronounced SE-induced reductions include Camkk2 (calcium/calmodulin-dependent protein kinase kinase 2), which is involved in actin assembly (26), Camkv (CaM kinase-like vesicle-associated protein), and the microtubule-associated proteins Map1a and Map1b. Two additional proteins of particular interest were Syngap1, a postsynaptic density-associated protein involved in excitatory synaptic signaling (25), and Slc6a1 (Gat1), a GABA transporter (26), both implicated in neurodevelopmental and epilepsy disorders (25, 26). All six exhibited significant main effects of SE (Camkk2: F(1,16) = 38.51, *p* < 0.0001; Camkv: F(1,16) = 59.24, *p* < 0.0001; Map1a: F(1,16) = 69.71, *p* < 0.0001; Map1b: F(1,16) = 29.99, *p* = 0.0003; Syngap1: F(1,16) = 25.80, *p* = 0.0001; Slc6a1: F(1,16) = 57.00, *p* < 0.0001), with reduced expression following SE regardless of PLX3397 treatment.

### SE-Induced astrocytic and injury-associated protein changes persist despite PLX3397 treatment

The proteomic analyses indicated that SE-induced changes in hippocampal astrocytic and injury-associated proteins, including GFAP, were largely unaffected by PLX3397 treatment (Fig. 2). To further examine these persistent glial responses, we performed immunofluorescence staining on the remaining PFA-fixed tissues collected 3 weeks after SE in our previous study (10), using IBA1 to label microglia and GFAP to label astrocytes (Fig. 3A). As previously demonstrated, IBA1-positive microglial cells are scarce in the PLX-treated groups compared to controls. In the hippocampi of control animals, GFAP-positive astrocytes exhibited a typical stellate morphology with thin, elongated processes. PLX3397-treated controls showed similar GFAP immunostaining patterns and astrocytic morphology. In contrast, SE induced pronounced changes in GFAP immunoreactivity that paralleled robust microgliosis in the hippocampus. GFAP-positive astrocytes in SE animals exhibited hypertrophy and increased GFAP immunoreactivity, consistent with our previous observations at this time point (27). These changes in GFAP immunoreactivity and astrocytic morphology persisted in PLX3397-treated SE animals despite a marked reduction in IBA1-positive microglia. These findings suggest that PLX3397 treatment did not substantially attenuate SE-induced astrogliosis despite significant microglial depletion.

**Figure 3.**
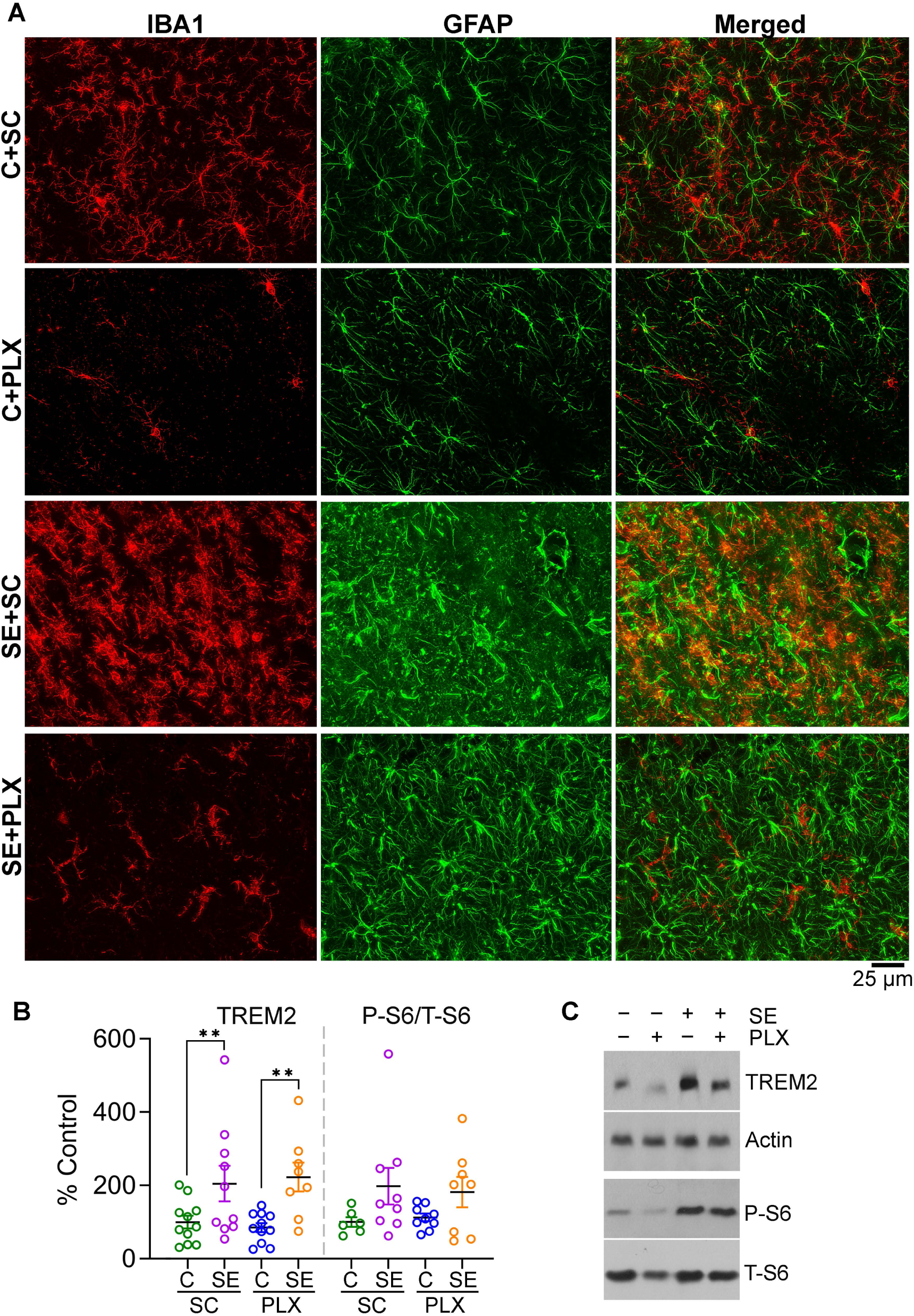
Effects of SE and PLX3397 treatment on glial responses and S6 phosphorylation. (A) Representative immunofluorescence images showing IBA1-positive microglia (red), GFAP-positive astrocytes (green), and merged images in control (C) and status epilepticus (SE) groups treated with standard chow (SC) or PLX3397 (PLX) (n = 4-6 / group. Scale bar, 25 µm. Images are maximum intensity projections of z-stacks. (B) Western blot quantification of triggering receptor expressed on myeloid cells 2 (TREM2) and the ratio of phosphorylated ribosomal protein S6 to total S6 (P-S6/T-S6). TREM2 protein levels were normalized to actin, and data are expressed as a percentage of the respective control group. (C) Representative Western blot images of TREM2, actin, P-S6, and total S6 (T-S6) across the four experimental groups. Each data point represents an individual biological sample (n = 8-11 per group for TREM2 and n = 6-9 per group for P-S6/T-S6). Data are presented as mean ± SEM. **p < 0.01 by two-way ANOVA with Tukey’s multiple comparison test.

**Figure 4.**
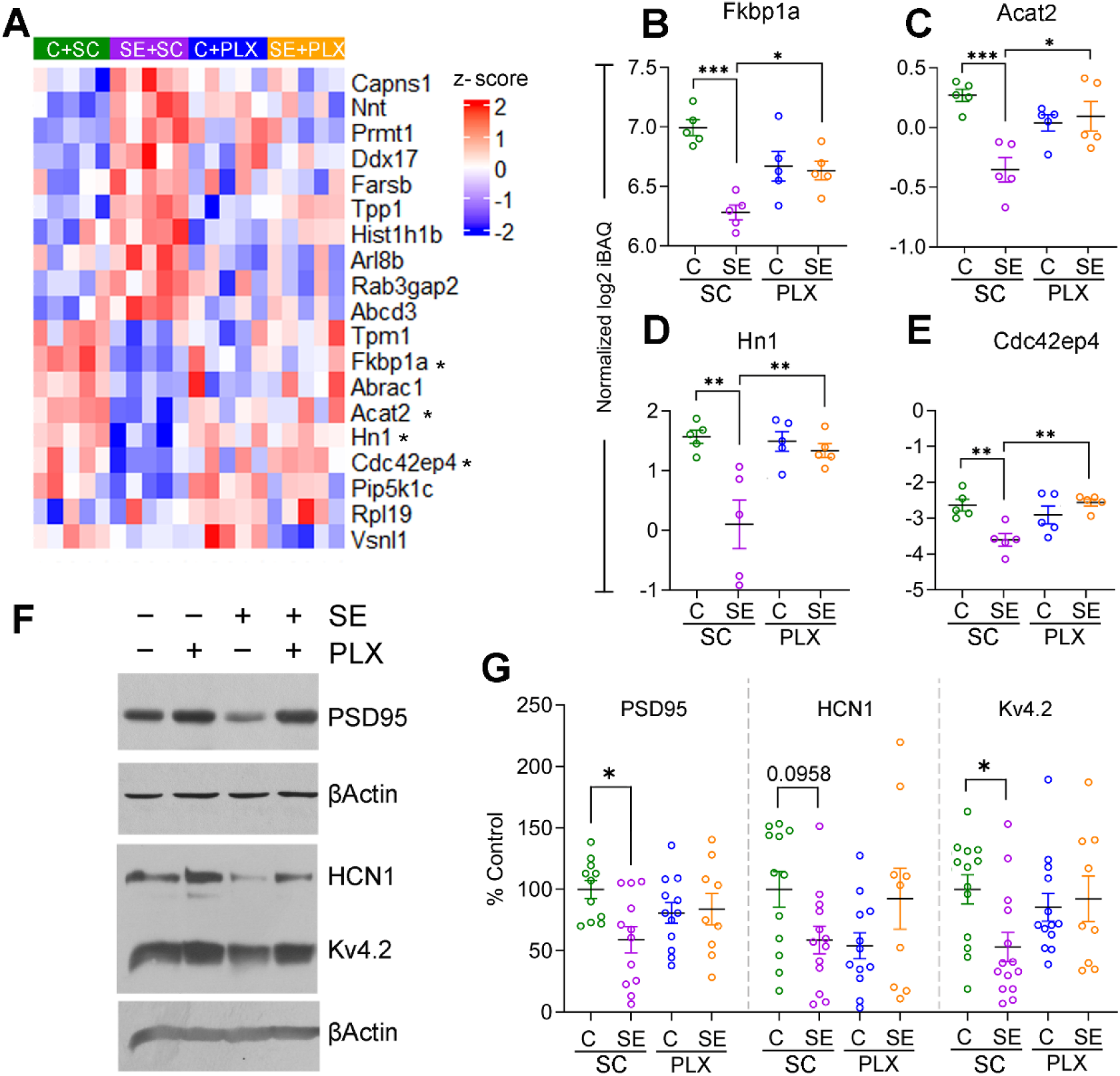
Proteins not fully rescued or partially restored by PLX3397 treatment following SE. (A) Heatmap showing the relative abundance of 19 proteins exhibiting differential responses to PLX3397 treatment following SE. Protein abundance values were standardized by row using Z-scores. Asterisks indicate proteins selected for individual visualization in panels B-E. (B-E) Scatter plots showing normalized log₂ iBAQ values for Fkbp1a (B), Acat2 (C), Hn1 (D), and Cdc42ep4 (E) across control (C) and status epilepticus (SE) groups treated with standard chow (SC) or PLX3397 (PLX). (F) Representative immunoblots for PSD95, HCN1, Kv4.2, and β-actin (loading control) across the four experimental groups. (G) Western blot quantification of synaptic and ion channel proteins reduced following SE and exhibiting varying degrees of restoration with PLX treatment (PSD95, HCN1, and Kv4.2). Protein levels were normalized to β-actin and expressed as a percentage of controls (n = 9-14 per group). Data are presented as mean ± SEM with individual data points overlaid. Statistical significance was determined using two-way ANOVA followed by Tukey’s multiple comparisons test. *p < 0.05, **p < 0.01, and ***p < 0.001. Although the reduction in HCN1 levels following SE did not reach statistical significance in the two-way ANOVA followed by Tukey’s multiple comparisons test (p = 0.0958), a separate t-test comparing the C+SC and SE+SC groups revealed a significant reduction in HCN1 levels following SE (p = 0.035).

Given the persistence of SE-induced astrocytic changes, we next examined whether PLX3397 treatment similarly affected microglia-associated signaling responses. CSF1R, the pharmacological target of PLX3397, and the microglial receptor TREM2 participate in interconnected signaling pathways that regulate microglial survival, metabolism, and activation (28). Both receptors engage PI3K/AKT signaling, which can regulate downstream mTOR activity (29–31). To determine whether SE-induced changes in these pathways persist following PLX3397 treatment, we assessed TREM2 protein levels and mTOR pathway activity, using phosphorylation of ribosomal protein S6 (P-S6) as a downstream readout (32), using immunoblotting (Fig. 3B-C).

TREM2 protein levels showed a significant main effect of SE [F(1,37) = 14.96, p = 0.0004], with significantly higher levels in the SE+SC group compared with controls (p = 0.002). However, PLX3397 treatment did not alter TREM2 levels in the SE group (SE+SC vs. SE+PLX, p > 0.99). In contrast, P-S6 levels showed no significant main effect of SE [F(1,28) = 0.1503, p = 0.7012], although the SE groups showed a modest, nonsignificant increase compared with controls (p = 0.28). P-S6 levels were variable across groups and were not significantly affected by PLX3397 treatment under either control or SE conditions (p > 0.05). Together with our earlier findings, these results suggest that SE-associated changes in TREM2 expression, astrocytic activation, and injury-related responses persist despite PLX3397 treatment and substantial microglial depletion (10).

### PLX3397 partially reverses SE-induced reductions in cellular and synaptodendritic proteins

Next, we examined SE-induced proteomic changes influenced by PLX3397 treatment and observed rescue in the abundance of proteins involved in calcium signaling, lipid metabolism, cell proliferation, and cytoskeletal organization (Fig. 4). These included Fkbp1a, a regulator of calcium channels and protein folding (33); Acat2, involved in cholesterol and fatty acid metabolism (34); Hn1, associated with dedifferentiation and cell proliferation (35); and Cdc42, a regulator of actin cytoskeleton dynamics (36). All four proteins exhibited reduced expression following SE (Fig. 4B-E), with PLX3397 treatment reversing the SE-induced reduction in Hn1 and restoring Cdc42 expression toward control levels. Together, these findings suggest that PLX3397 selectively modulates SE-altered proteins involved in cellular signaling, cytoskeletal organization, and metabolic homeostasis. Post hoc comparisons revealed significant reductions in the expression of all four proteins in the SE+SC group compared with controls (Fkbp1a: *p* = 0.0001; Acat2: *p* = 0.0009; Hn1: *p* = 0.0021; Cdc42: *p* < 0.01), with significant increases following PLX3397 treatment in Hn1 (*p* = 0.0088) and Cdc42 (*p* = 0.0043). Significant SE × PLX3397 interactions were observed for Fkbp1a (F(1,16) = 15.31, *p* = 0.0012) and Acat2 (F(1,16) = 13.97, *p* = 0.0018). Hn1 exhibited significant main effects of SE (F(1,16) = 12.01, *p* = 0.0032) and PLX3397 treatment (F(1,16) = 6.14, *p* = 0.0246), whereas Cdc42 exhibited a significant main effect of SE (F(1,16) = 4.553, *p* = 0.0487).

To further evaluate the effects of PLX3397 on SE-induced alterations in dendritic and synaptic proteins, we examined representative synaptic and dendritic ion channel proteins by immunoblotting (Fig. 4F-G). The postsynaptic density protein 95 (PSD95), which plays a critical role in synaptic organization and function (37), showed a significant interaction between SE and PLX3397 treatment [F(1,40) = 5.028, *p* = 0.0306], with reduced abundance in the SE+SC group compared to the control group (*p* = 0.0023). Two dendritically enriched ion channels, HCN1 and Kv4.2, which are highly expressed in CA1 pyramidal neurons and known to decrease following seizure insults (32, 38–41), also showed significant interactions between SE and PLX3397 treatment [HCN1: F(1,42) = 7.075, *p* = 0.0110; Kv4.2: F(1,45) = 4.225, *p* = 0.0457]. Kv4.2 expression was significantly reduced in the SE+SC group compared with controls (*p* = 0.0459), whereas HCN1 showed a similar but nonsignificant reduction (*p* = 0.0950). In contrast, neither HCN1 nor Kv4.2 expression in the SE+PLX group differed significantly from C+SC controls (both *p* > 0.05). Taken together, these findings indicate that SE induces persistent alterations in proteins associated with synaptodendritic structure and function, some of which may be partially normalized by reducing microglial numbers with PLX3397 treatment.

### SE-induced disruption of cytokine profiles and coordination that is not rescued by PLX3397 treatment

Multiplex ELISA analysis revealed selective effects of SE on hippocampal cytokine levels three weeks following SE induction (Fig. 5A-L). Among the 12 cytokines examined, IL-1α, IL-4, TNF-α, and IL-10 were significantly reduced in SE+SC rats compared with controls, whereas IL-1β, IL-2, IL-5, IL-6, IL-12, IL-13, IFN-γ, and GM-CSF remained unaltered across the experimental groups. PLX3397 treatment did not significantly alter hippocampal cytokine levels within either control or SE groups. Together, these findings indicate that SE selectively reduces hippocampal levels of a subset of cytokines and that PLX3397 treatment does not significantly modify these reductions. Two-way ANOVA revealed significant main effects of SE for IL-1α (F(1,16) = 12.55, p = 0.0027), IL-4 (F(1,17) = 10.66, p = 0.0046), TNF-α (F(1,17) = 14.96, p = 0.0012), and IL-10 (F(1,15) = 12.27, p = 0.0032). A significant main effect of PLX3397 treatment was observed only for IL-4 (F(1,17) = 4.607, p = 0.0466), with no significant SE × PLX3397 interactions detected for any of the cytokines examined. Tukey’s post hoc multiple comparisons confirmed significant reductions in IL-1α (p = 0.0130), IL-4 (p = 0.0214), TNF-α (p = 0.0061), and IL-10 (p = 0.0151) in the SE+SC group compared with controls, with no significant differences between C+SC and C+PLX or between SE+SC and SE+PLX groups (all p > 0.05).

**Figure 5.**
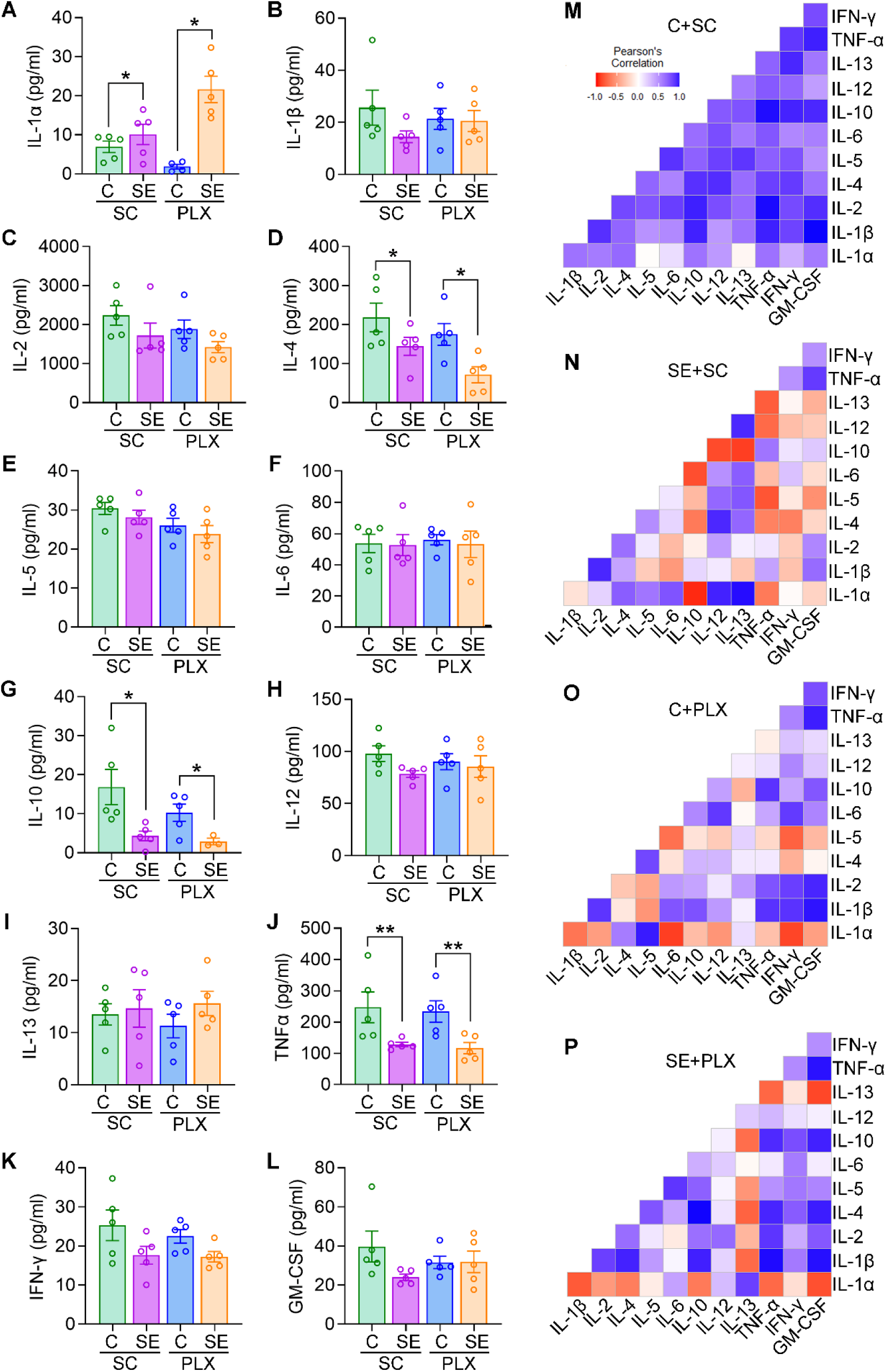
ELISA profiling and correlation analysis of hippocampal cytokines. (A-L) Cytokine concentrations measured by multiplex ELISA in whole hippocampal homogenates across experimental groups: control (C) and SE with standard chow (SC) or PLX treatment. Panels show levels of IL-1α (A), IL-1β (B), IL-2 (C), IL-4 (D), IL-5 (E), IL-6 (F), IL-10 (G), IL-12 (H), IL-13 (I), TNF-α (J), IFN-γ (K), and GM-CSF (L). Data are presented as mean ± SEM with individual data points overlaid. *p < 0.05 and **p < 0.01 by two-way ANOVA with Tukey’s multiple comparison test. (M-P) Pearson correlation heatmaps depicting relationships among cytokine levels within each experimental condition. The color scale shows correlation coefficients (r), with red indicating negative correlations and blue indicating positive correlations.

Although there are relatively slight changes in overall cytokine levels, correlation analyses showed widespread changes in cytokine network organization within the hippocampus at 3 weeks after SE (Fig. 5M-P; Supplementary Fig. 5). In the hippocampus of C+SC rats (Fig. 5M), the overall cytokine profile displayed a structured pattern of mostly positive correlations, indicating coordinated regulation under normal conditions. After SE (Fig. 5N), this coordinated network was significantly disrupted, with weaker positive correlations and more negative correlations emerging, suggesting a reorganization of cytokine relationships beyond individual protein-level changes. PLX3397 treatment alone (C+PLX; Fig. 5O) slightly altered the correlation structure relative to controls, suggesting that reducing microglial numbers in the hippocampus partially reshapes baseline cytokine interactions. In the SE+PLX group (Fig. 5P), the correlation network remained distinct from that of controls, with a pattern unlike those observed in the SE+SC and C+PLX groups. Taken together, these findings indicate that both SE and PLX3397 alone can disrupt basal cytokine relationships.

## Discussion

To investigate why post-SE treatment with PLX3397 reduced microgliosis without improving cognitive function in our previous study (10), we performed proteomic analysis of hippocampal samples from the same rat cohorts. Our goal was to identify molecular mechanisms that might underlie persistent cognitive deficits despite reduced microgliosis. SE was the dominant factor shaping hippocampal protein expression profiles, with pronounced alterations in pathways associated with synaptic integrity and neuronal health (Fig. 1 and Supplementary Figs. 1-4). SE-induced increases in astrocytic reactivity, lipid-associated, and injury-related proteins persisted despite reduced microgliosis (Figs. 2-3), although the PLX3397 treatment partially normalized a subset of neuronal and synaptic proteins (Fig. 4). Cytokine and network-level correlation analyses revealed persistent alterations in hippocampal cytokine levels and inflammatory signaling (Fig. 5). Thus, PLX3397-mediated reductions in microgliosis were insufficient to reverse SE-induced molecular changes, potentially explaining the lack of cognitive improvement in PLX3397-treated SE rats.

Pharmacological and genetic strategies to reduce or deplete microglia in epilepsy have yielded variable outcomes. Cre-LoxP approaches targeting CX3CR1 worsened seizure severity following microglial depletion after SE (6). In contrast, pharmacological CSF1R inhibition with PLX3397, PLX5622, or GW2580 has been associated with reduced seizure frequency or modest cognitive improvement, depending on the timing and the experimental model (4, 5, 11, 42). GW2580 improved spatial but not recognition memory (5), whereas PLX3397 improved recognition memory without affecting seizures in other studies (4, 42). Post-SE PLX5622 treatment improved behavioral performance during chronic epilepsy without significantly altering seizure outcomes in mice (11). In our pilocarpine rat SE model, PLX3397 reduced hippocampal microgliosis but did not improve recognition or spatial memory (10). Collectively, these findings suggest that the effects of microglial depletion on seizures, epileptogenesis, and cognitive outcomes depend on intervention timing and duration, experimental model, and species used, potentially reflecting the evolving roles of microglia during epileptogenesis and chronic epilepsy (for review, see (3)).

Several DEPs identified here align with prior findings linking these pathways to SE- and epilepsy-related pathology (43). Previous proteomic analyses from our group identified similar hippocampal alterations two weeks after pilocarpine-induced SE in animals with severe pathology (20), whereas the present study revealed broader changes in immune-related and neuronal organization pathways at three weeks post-SE. ACAT2 dysregulation has been observed in glioma-associated seizures (34), and Cdc42 has been implicated in seizure-related remodeling (36). Reduced FKBP1A expression has been linked to seizure activity in Nodding syndrome (33), elevated PRMT1 expression to epilepsy-associated neurodevelopmental disorders, including Rett and Fragile X syndromes (44, 45), and decreased Camkk2 signaling to seizure-induced neuronal injury (46). CD44 and S100a4 were also markedly elevated after SE, consistent with previous findings following CNS injury (22, 23). These observations reinforce the potential contributions of neuroinflammation, astrocyte reactivity, and neuronal remodeling to epileptogenesis and related cognitive deficits.

More broadly, the proteomic profile suggests that PLX3397 differentially affected injury-associated pathways after SE. Although some neuronal and synaptic proteins were partially normalized, GFAP, Vim, CD44, S100a4, Apoe, and Clu remained elevated in the SE+PLX group. These proteins are associated with reactive glial responses, lipid transport, inflammation, and tissue remodeling. Increased Flnc expression was consistent with ongoing cytoskeletal reorganization. Reduced Camkk2 expression and only partial recovery of dendritic ion channel proteins, such as HCN1 and Kv4.2, indicate that PLX3397 treatment did not fully normalize molecular alterations associated with neuronal dysfunction.

Persistent elevations in astrocyte-associated proteins, including GFAP, S100A4, and vimentin, together with GFAP immunostaining showing sustained astrocytic hypertrophy, indicate that astrocytic reactivity persisted despite reduced microgliosis. This reactivity may contribute to persistent learning and memory deficits, although causality cannot be established. These findings differ from our previous report of reduced hippocampal GFAP immunoblot signal following PLX3397 treatment (10). This discrepancy may reflect methodological differences between the two assays. Immunoblotting separates proteins by molecular weight, whereas standard bottom-up proteomics quantifies peptides and may not distinguish full-length GFAP from its cleavage products. Changes in the relative abundance of full-length GFAP and its fragments could affect the immunoblot signals without corresponding changes in overall GFAP abundance or astrocyte morphology (20, 47, 48). Given that GFAP cleavage occurs after SE (27), this idea requires further investigation using band-specific immunoblot analysis and fragment-aware proteomics.

Importantly, in our study, PLX3397 treatment via inhibition of CSF1R reduced, but did not completely eliminate, hippocampal microglia (10). At 3 weeks after SE, TREM2 and P-S6, an mTOR-associated readout, remained elevated despite microglial reduction. The TREM2 finding is consistent with increased *Trem2* mRNA reported 7 days after SE (11, 49). Persistent TREM2 and P-S6 signals may indicate altered signaling in residual microglia, but our whole-tissue measurements cannot establish their cellular source or causal roles in memory deficits. Although CSF1R, TREM2, and mTOR pathways interact in microglia (29), we did not directly measure CSF1R activity and therefore cannot establish a mechanistic link among these pathways after SE. Peripheral monocytes expressing TREM2 (50, 51) can also enter the brain after SE (52–54). Consequently, persistent TREM2 signals may originate from residual microglia, infiltrating monocytes, or both. Cell-type-specific studies are needed to determine how these pathways together respond to SE and CSF1R inhibition.

Alterations in GFAP, TREM2, and mTOR-associated proteins occurred alongside broader changes in hippocampal cytokine regulation. At 3 weeks post-SE, IL-4, IL-10, and TNF-α levels were reduced, whereas IL-1α, GFAP, TREM2, and P-S6 levels remained elevated, despite microglial abundance being lower than in controls (10). Earlier post-SE studies reported increased hippocampal mRNA expression of several proinflammatory cytokines (IL-1β, IL-6, TNF-α, and IL-1α) and immune-regulatory genes (TGFβ and IL-10RA), all of which returned to basal levels after one week of PLX5622 treatment (11). In chronic epilepsy, PLX3397 reduced expression of microglia-associated genes, including EMR1, AIF1, and IRF8, within inflammatory gene module 18 (4). Although CSF1R inhibition may suppress inflammatory transcriptional programs, persistent increases in TREM2 and P-S6 at 3 weeks post-SE may reflect sustained or distinct signaling pathways less sensitive to microglial depletion. These differences may also reflect the evolving functions and activation states of microglia during epileptogenesis and chronic epilepsy (3).

Another key observation was that cytokine levels were positively correlated under control conditions, suggesting coordinated immune regulation. This correlation structure was disrupted after SE and was not restored by PLX3397. Altered cytokine correlations were also observed in the C+PLX group, particularly involving IL-1α, an alarmin cytokine released during cellular injury that can promote inflammatory signaling and immune-cell recruitment (55). These findings suggest that both SE and PLX3397 treatment are associated with hippocampal immune-network organization. Although cytokine coordination patterns are not commonly examined in epilepsy studies, they may provide insight beyond individual cytokine levels. However, the functional significance of these patterns remains unclear.

Several limitations should be considered when interpreting the present proteomic findings and prior behavioral outcomes (10). First, PLX3397 bioavailability in rats is lower than in mice and may more closely resemble that observed in humans (56). In addition, although CSF1R inhibitors such as PLX3397 are widely used to target microglia, CSF1R is also expressed in peripheral immune populations, including monocytes, macrophages, dendritic cells, and hematopoietic progenitors (16, 57). Therefore, some effects of PLX3397 may not be restricted to resident microglia. Dendritic cell populations have also been reported to increase following SE (58), although their contribution to epileptogenesis remains largely unexplored. Additional limitations include treatment timing, the lack of direct measurements of CSF1R signaling, a relatively small sample size (n = 5 per group) for proteomic analyses, and assessment at only a single time point in male rats. Furthermore, because the analyses used whole hippocampal homogenates containing multiple cell types, the cellular sources of the observed molecular changes could not be determined. Future studies incorporating larger cohorts, female animals, multiple time points, and cell-specific approaches will be important for clarifying how CSF1R inhibition influences neuroimmune signaling during epileptogenesis.

In summary, SE is the primary driver of persistent alterations in hippocampal protein and cytokine profiles, involving neuronal, synaptic, astrocytic, and immune-associated pathways. Many changes persisted despite partial microglial depletion with PLX3397, indicating that reducing microglial abundance alone has limited effects on SE-associated molecular remodeling. Persistent neuroimmune and injury-associated signaling occurring during epileptogenesis may therefore involve multiple cell populations and pathways beyond those mediated by CSF1R-sensitive microglia.

## Abbreviations

BP: biological processes
C: Control
CC: cellular components
CSF1R: Colony-stimulating factor 1 receptor
DEP: differentially expressed proteins
ERK: extracellular-signal-regulated kinase
GO: gene ontology
iBAQ: Intensity-Based Absolute Quantification
KEGG: Kyoto Encyclopedia of Genes and Genomes
KNN: K-nearest neighbors
MF: molecular functions
mTOR: mechanistic target of rapamycin
PLS-DA: Partial Least Squares Discriminant Analysis
PSD95: Postsynaptic density protein 95
PLX: PLX3397; Pexidartinib
SE: Status epilepticus
TLE: Temporal lobe epilepsy
SC: Standard chow

## Declarations

### Ethics approval and consent to participate

Purdue University’s Institutional Animal Care and Use Committee approved all animal procedures (Protocol #1309000927).

### Consent for publication

Not applicable.

### Availability of data and materials

The datasets used and/or analyzed during the current study are available from the corresponding author on reasonable request.

### Competing interests

The authors declare that they have no competing interests.

### Funding

This work was supported by the National Institute of Neurological Disorders and Stroke [NS096234 (ALB)], and by the Department of Biological Sciences and Dedman College of Humanities and Sciences at Southern Methodist University [Laboratory startup funds (ALB)].

### CRediT authorship contribution statement

**Season K. Wyatt-Johnson:** Writing – original draft, Writing – review & editing, Conceptualization, Investigation, Formal analysis. **Yibo Li:** Formal Analysis, Writing – review & editing. **Zahra Sadri:** Investigation, Formal Analysis; **Uma K. Aryal:** Investigation, Formal Analysis. **Amy L. Brewster:** Writing – review & editing, Methodology, Conceptualization, Funding acquisition, Supervision. All authors reviewed the manuscript.

## Acknowledgments / Declarations

During the preparation of this work, the author(s) used ChatGPT and Grammarly to correct grammar. After using this tool/service, the author(s) reviewed and edited the content as needed and take(s) full responsibility for the content of the published article.

The current study is a direct follow-up to our previous work, titled “Suppression of Microgliosis With the Colony-Stimulating Factor 1 Receptor Inhibitor PLX3397 Does Not Attenuate Memory Defects During Epileptogenesis in the Rat” (Front Neurol. 2021 Jun 3;12:651096). The proteomic analyses reported in the present study were performed using leftover hippocampal tissues from the same cohort of rats used in the previous study. Therefore, we reproduced the immunohistochemical images for IBA1 (a microglial marker) from a portion of Figure 5A of the original publication and included them as Figure 1 in the current manuscript to provide relevant experimental context. Appropriate attribution to the original publication has been provided in the figure legend.

## Supplementary information (2 files)

Supplementary Table S1. Significantly altered proteins in each comparison. Supplementary figures and figure legends.

## Notes

### Competing Interest Statement

The authors have declared no competing interest.

