## Supplementary Figures for "Hippocampal Proteomic Alterations Induced by Status Epilepticus Persist Following CSF1R-Mediated Microglial Depletion"

[1]Department of Psychological Sciences, Purdue University, West Lafayette, IN, 47907, USA; [2]Department of Microbiology and Immunology, Indiana University School of Medicine, Indianapolis, IN, USA; [3]Department of Biological Sciences, Southern Methodist University, Dallas, TX, 75205, USA; [4]Department of Comparative Pathobiology, Purdue University, West Lafayette, IN, 47907, USA; [5]Department of Biochemistry and Molecular Biology, Oklahoma State University, Stillwater, OK, 74078, USA.

*Corresponding Authors:
Season K. Wyatt-Johnson, Ph.D.
Research Assistant Professor
Department of Microbiology and Immunology
Indiana University School of Medicine
950 W. Walnut St., Bldg. R2, Room 359
Indianapolis, IN 46202-5181, USA.
Tel: 317-274-7590
Email: seasjohn@iu.edu

Amy L. Brewster, Ph.D.
Associate Professor
Department of Biological Sciences
Dedman College of Humanities & Sciences
Southern Methodist University
6501 Airline Rd, Dallas, TX 75205, USA.
Office: DLSB 240; Lab DLSB 215/219
Tel: 214-768-5949
Email: albrewster@smu.edu

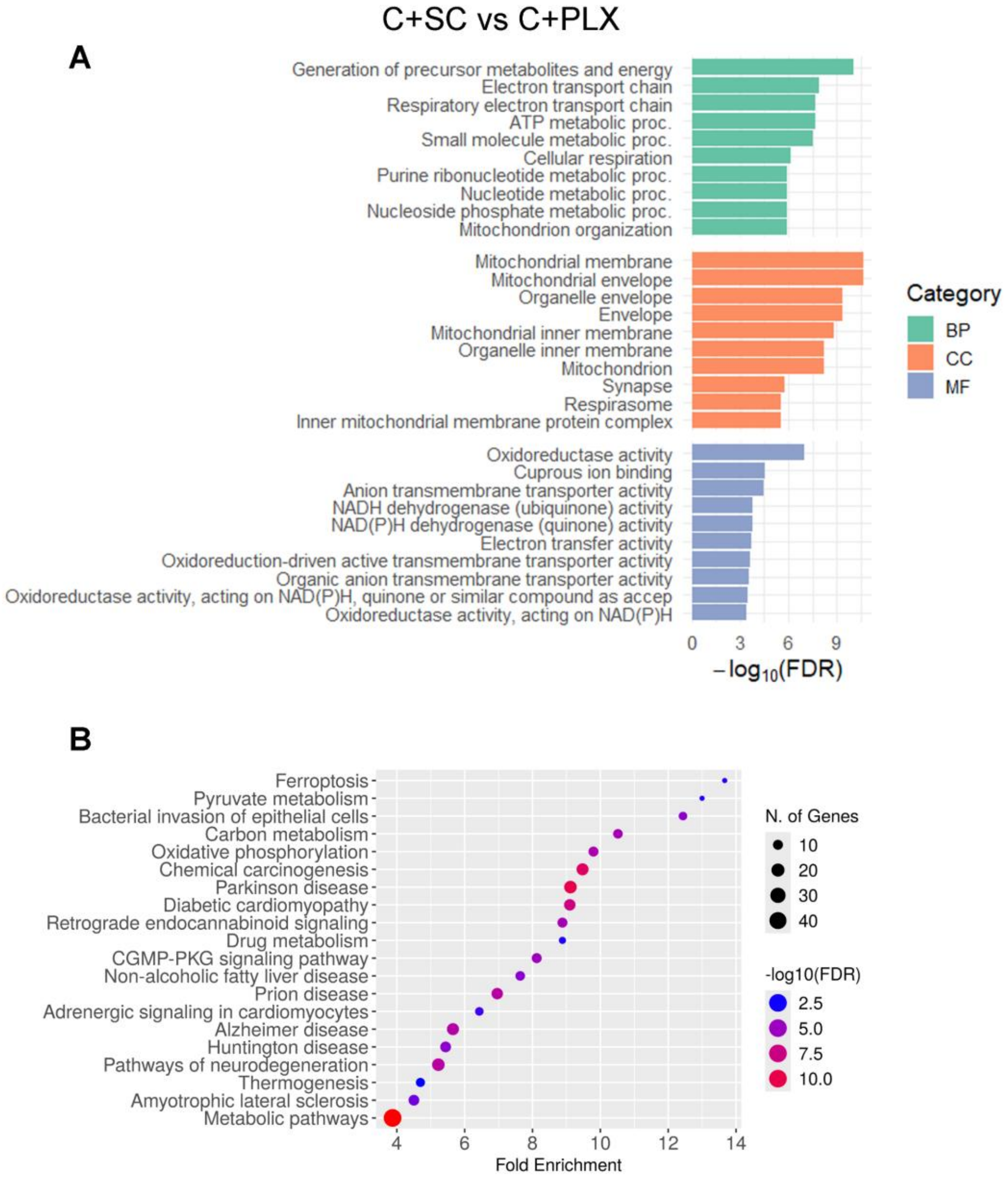


**Supplementary Figure 1. Functional enrichment analysis of C+SC vs. C+PLX.** (A) Gene Ontology (GO) enrichment analysis of biological processes (BP), cellular components (CC), and molecular functions (MF). (B) KEGG pathway enrichment analysis, with dot size representing the number of genes and color indicating statistical significance ($-\log_{10}$ FDR). Abbreviations: C, control (without status epilepticus); SC, standard chow; PLX, PLX3397; SE, status epilepticus.

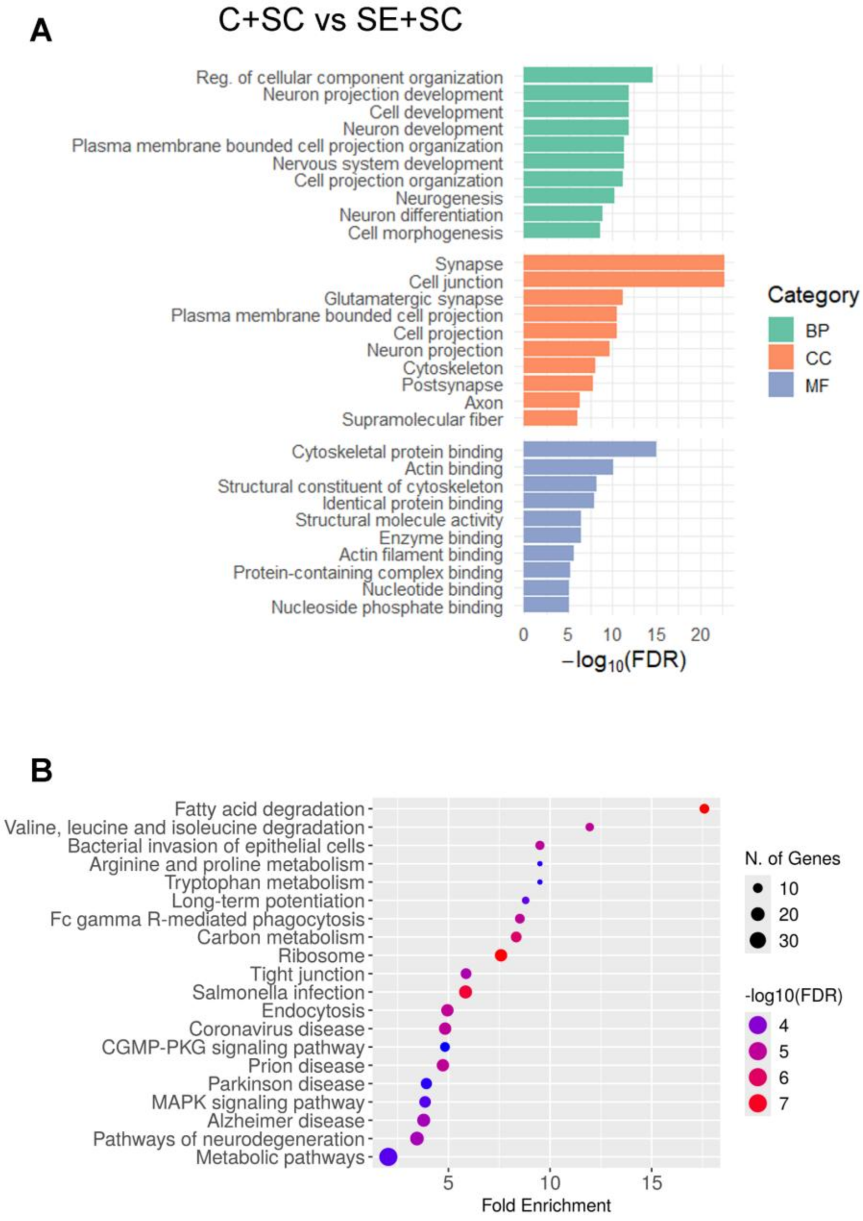


**Supplementary Figure 2. Functional enrichment analysis of C+SC vs. SE+SC.** (A) Gene Ontology (GO) enrichment analysis of biological processes (BP), cellular components (CC), and molecular functions (MF). (B) KEGG pathway enrichment analysis, with dot size representing the number of genes and color indicating statistical significance ($-\log_{10}$ FDR). Abbreviations: C, control (without status epilepticus); SC, standard chow; PLX, PLX3397; SE, status epilepticus.

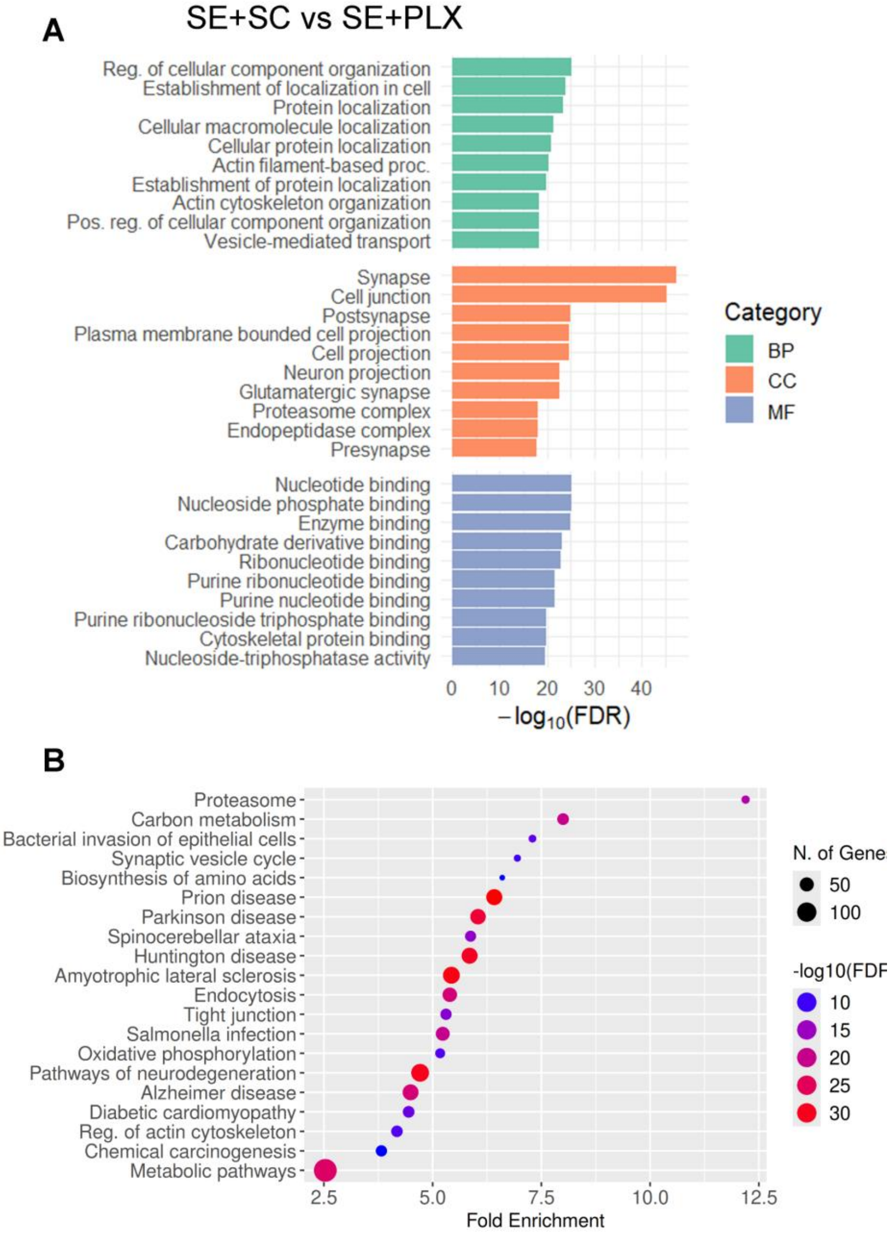


**Supplementary Figure 3. Functional enrichment analysis of SE+SC vs. SE+PLX.** (A) Gene Ontology (GO) enrichment analysis of biological processes (BP), cellular components (CC), and molecular functions (MF). (B) KEGG pathway enrichment analysis, with dot size representing the number of genes and color indicating statistical significance ($-\log_{10}$ FDR). C, control (without status epilepticus); SC, standard chow; PLX, PLX3397. Abbreviations: C, control (without status epilepticus); SC, standard chow; PLX, PLX3397; SE, status epilepticus.

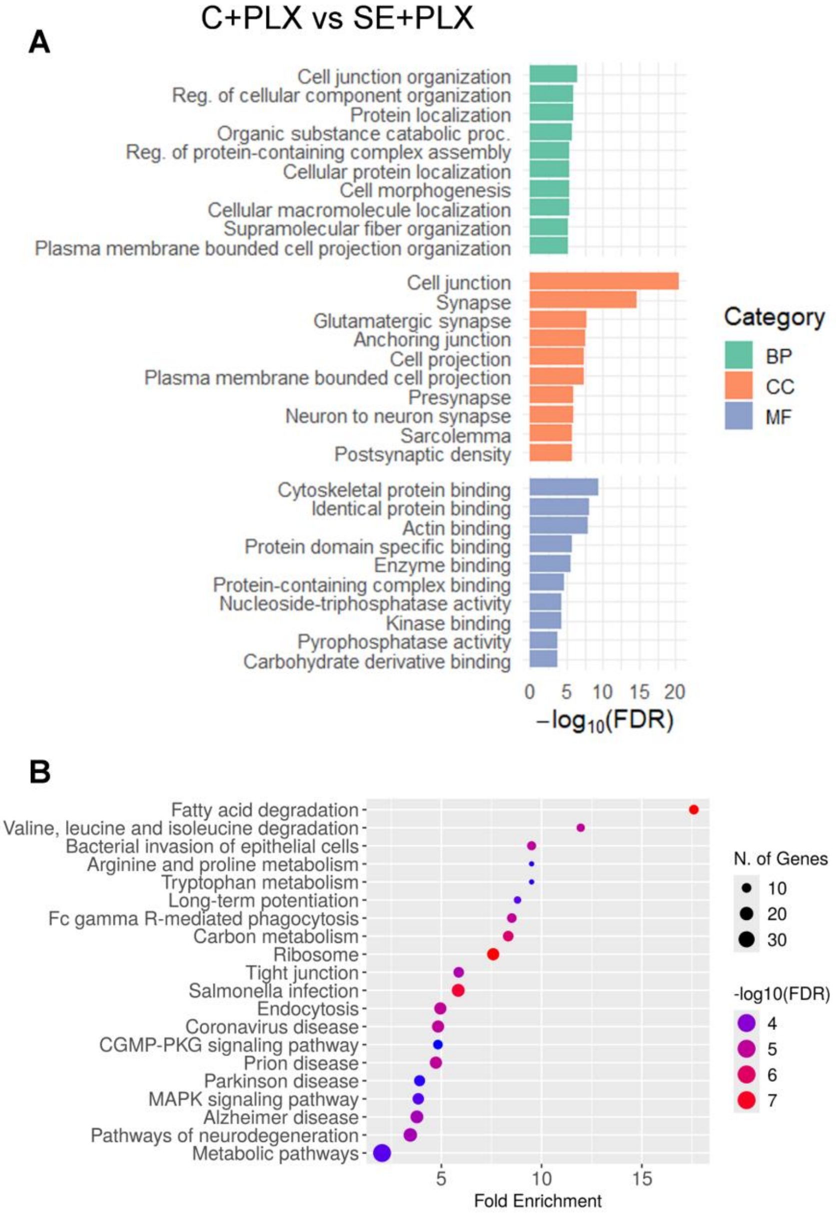



**Supplementary Figure 4. Functional enrichment analysis of SE+SC vs. SE+PLX.** (A) Gene Ontology (GO) enrichment analysis of biological processes (BP), cellular components (CC), and molecular functions (MF). (B) KEGG pathway enrichment analysis, with dot size representing the number of genes and color indicating statistical significance ($-\log_{10}$ FDR). C, control (without status epilepticus); SC, standard chow; PLX, PLX3397. Abbreviations: C, control (without status epilepticus); SC, standard chow; PLX, PLX3397; SE, status epilepticus.

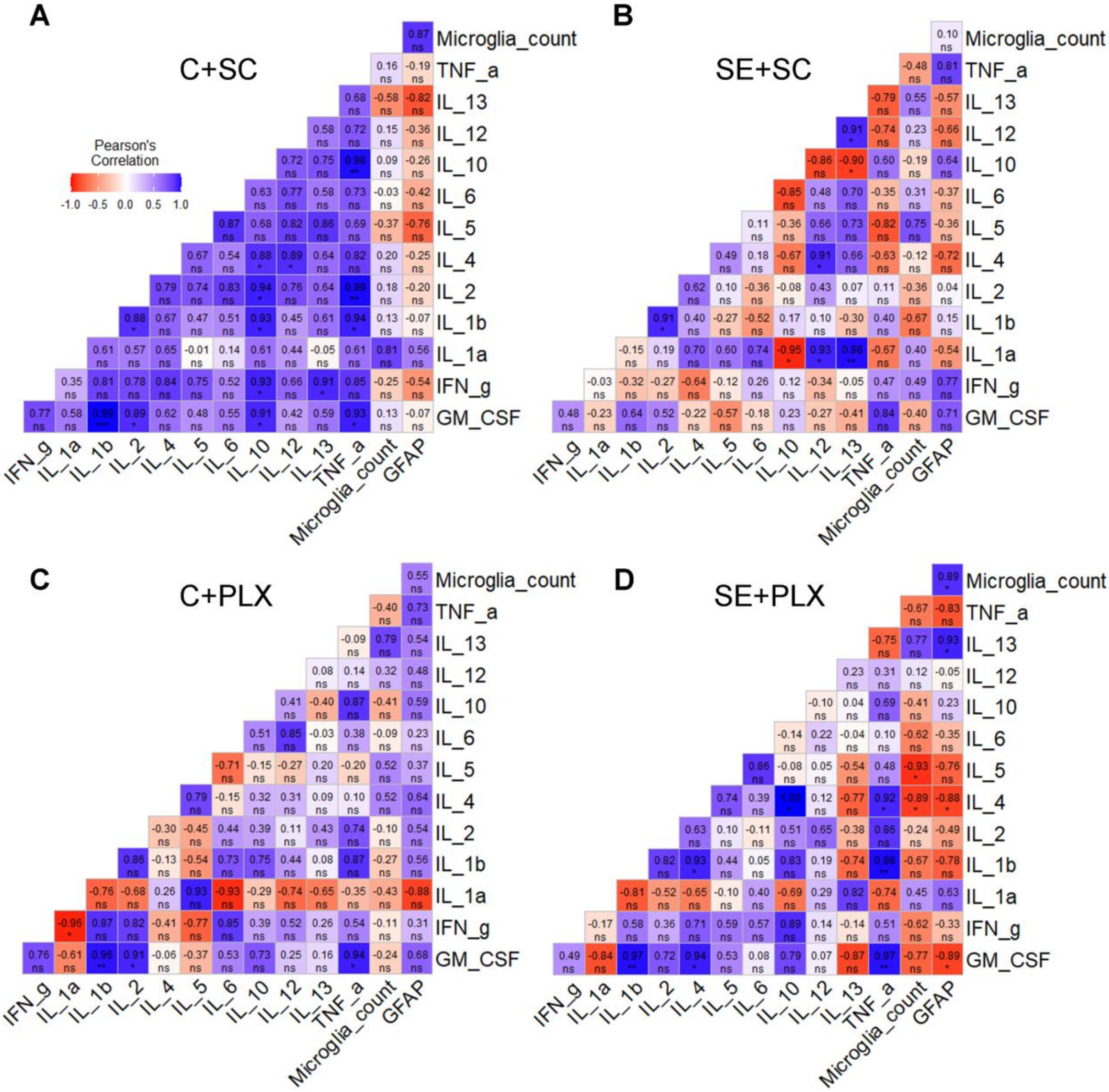


**Supplementary Figure 5. Correlation analysis of hippocampal cytokines and glial markers.** (A-D) Pearson correlation heatmaps showing relationships among hippocampal cytokine levels, microglial counts, and astrocytic GFAP levels in C+SC (A), SE+SC (B), C+PLX (C), and SE+PLX (D) groups. Each cell displays the Pearson correlation coefficient (r) and its statistical significance. Red indicates negative correlations, and blue indicates positive correlations. ns, $p \geq 0.05$; *$p < 0.05$; **$p < 0.01$; and ***$p < 0.001$. Abbreviations: C, control (without status epilepticus); SC, standard chow; PLX, PLX3397; SE, status epilepticus.

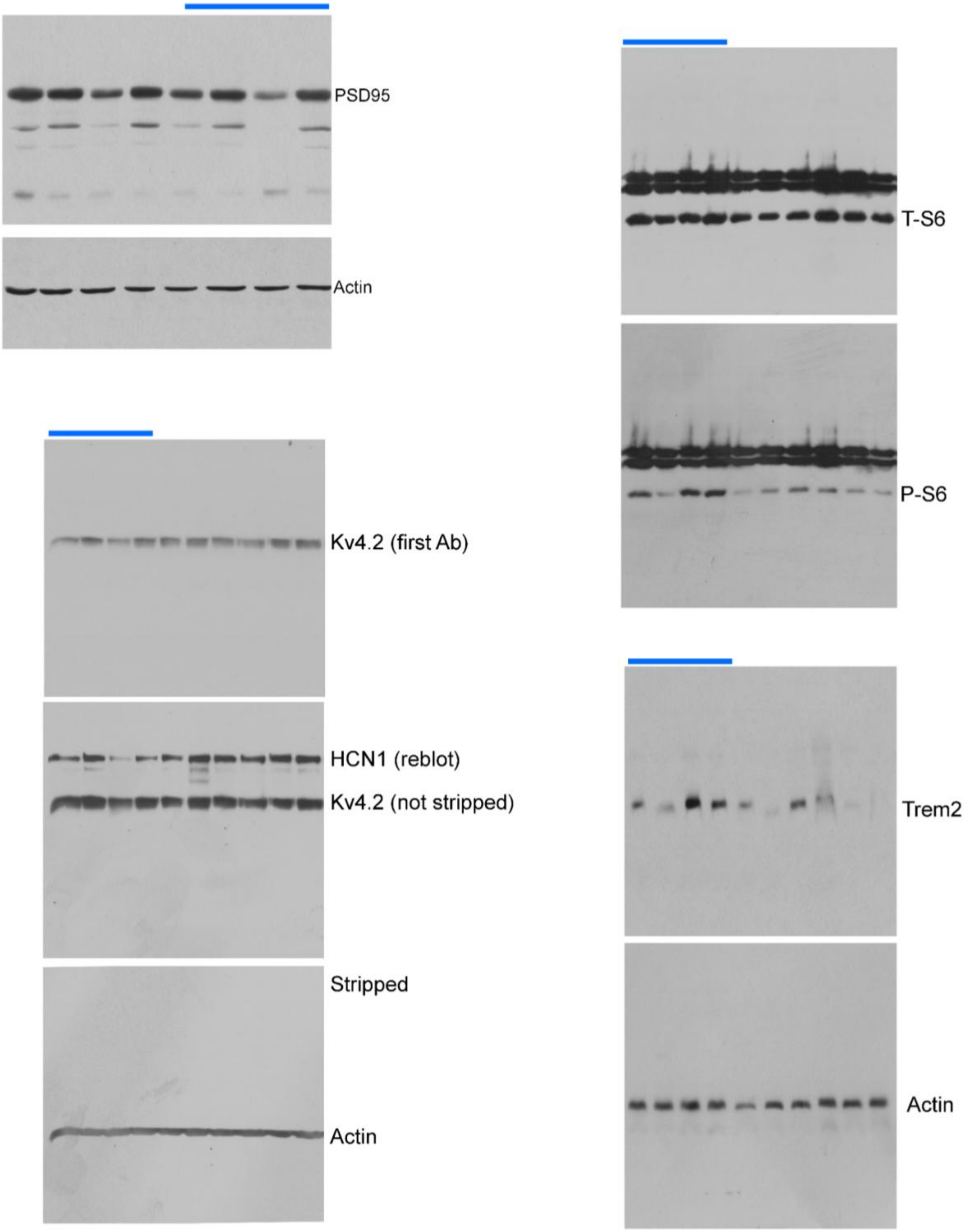



**Supplementary Figure 6. Raw, uncropped Western blots corresponding to Figures 3 and 4.** Blue lines indicate the sample lanes presented in the main figures.
